# H1N1 infection induces mucosal immune dysregulation and gut dysbiosis during pregnancy that is partially mitigated by oseltamivir

**DOI:** 10.64898/2026.12.15.774201

**Authors:** Brittany Seibert, Haley A. Hallowell, Maclaine A. Parish, Jennifer A. Liu, Sabal Chaulagain, Oscar Hernandez, Patrick Creisher, Han-Sol Park, Joseph P. Hoffmann, Katti Crakes, Jotham Suez, Sabra L. Klein

## Abstract

Influenza A virus (IAV) infection during pregnancy increases the risk of hospitalization and adverse perinatal outcomes, for which oseltamivir remains the standard of care for controlling virus replication. The maternal gut microbiome and immune system interact to maintain metabolic and immune homeostasis during pregnancy, and disrupting this balance can restrict placental growth and yield smaller offspring. While predominantly a respiratory pathogen, IAV H1N1 infection disrupts distal mucosal sites, including the intestine, yet little is known about whether this occurs during pregnancy or whether antiviral treatment can mitigate these changes. We infected pregnant mice with 2009 H1N1 at mid-gestation, treated a subset with oseltamivir beginning 48 hours post-infection, and characterized the fecal microbiome, intestinal barrier permeability, and immune cell populations. Beyond pulmonary inflammation, infected dams developed colonic inflammation and epithelial barrier disruption, along with dysregulated γδ T cell function and increased bacterial translocation. Functional profiling of the gut microbiome revealed enrichment of LPS biosynthesis and transport, aerobic respiration, and cardiolipin synthase genes, which mediate production of the proinflammatory bacterial lipid cardiolipin. Oseltamivir reduced maternal morbidity, infection-associated growth restriction in developing offspring and reversed impacts on the gut microbiome, although colonic γδ T cell dysregulation and barrier disruption were only partially resolved. Because microbial and fetal growth outcomes improved while intestinal immune dysregulation persisted, these data suggest the gut microbiome, more than maternal mucosal immunity, underlies IAV-associated growth restriction, which could inform therapeutic strategies to improve maternal and child health.

## Importance

Influenza during pregnancy increases risk of hospitalization and adverse outcomes for both mother and infant, though the underlying mechanisms remain incompletely understood. Using a pregnant mouse model, this study examined whether influenza infection during pregnancy disrupts the maternal gut microbiome and mucosal immunity, and whether antiviral medication could mitigate the effects of infection on maternal and fetal outcomes. Following infection, pregnant mice exhibited significant alterations in gut bacterial function, a weakened intestinal barrier, and increased intestinal inflammation. These changes corresponded with offspring that were significantly smaller at birth compared to those of uninfected dams. Treatment with oseltamivir, the only antiviral currently recommended during pregnancy, mitigated maternal illness, microbiome disruption, and offspring growth restriction. These findings identify the maternal gut as an important, previously underappreciated site of influenza-associated pathology during pregnancy and suggest that antiviral treatment may help preserve maternal and fetal health during infection.

## Introduction

Influenza viruses are a major public health burden, causing an estimated 1 billion infections worldwide annually, with clinical presentations ranging from asymptomatic to severe disease. Pregnant women are at greater risk of developing severe disease and death following seasonal and pandemic influenza A virus (IAV) infection (1, 2), with seasonal IAV reported to infect between 483 and 1,097 per 10,000 pregnant women annually (3). This elevated risk was evident in both the 1918 and 2009 H1N1 pandemics. During the 1918 pandemic, pregnant women experienced a mortality rate of 27% compared to 1% among age-matched non-pregnant women (4, 5). The 2009 H1N1 pandemic similarly documented pregnant women at increased risk of intensive care unit admissions, accounting for 5% of the influenza deaths in the United States (1, 6). Although there is no evidence of vertical transmission for H1N1, IAV infection during pregnancy is associated with adverse perinatal and fetal outcomes, including stillbirth, preterm birth, and low birth weight (1, 7, 8). For example, severe maternal IAV infection during the 2009 H1N1 pandemic was associated with increased rates of reduced birth weight and preterm birth (43.8% and 63.6%, respectively) compared to pregnancies of non-infected women (8.2% and 12.3%, respectively) (9). IAV infection during pregnancy also has been linked to long-term consequences in offspring, including increased risk of neuropsychiatric and metabolic disorders in offspring (10, 11). Respiratory viruses that do not replicate at the maternal fetal-interface cause systemic maternal immune activation (MIA) that also can cause detrimental pregnancy and adverse fetal outcomes (12). Despite these significant maternal and fetal risks, the maternal determinants of increased morbidity during IAV infection are not fully understood.

The existing literature on maternal host factors during IAV infection in pregnancy has focused on hormonal and placental immune responses (1, 13, 14), vascular inflammation (15), and TLR7 signaling (5), while the maternal microbiome remains poorly characterized. Intestinal microbes help maintain homeostasis by contributing to physical defenses against invading pathogens, metabolic activity, signaling along the gut-brain axis, and immune regulation, with studies showing that these microbes also influence metabolic, hormonal, and immunological changes during pregnancy (16, 17). The intestinal microbiome changes dynamically throughout pregnancy alongside other maternal adaptations, with the first-trimester composition more closely resembling that of non-pregnant women than the third-trimester composition (18, 19). Because the microbiome contributes to numerous physiological processes, shifts in its composition during pregnancy have been shown to influence fetal growth and development (17). These effects are reflected clinically, as gut dysbiosis during pregnancy has been associated with complications including gestational diabetes, preterm birth, diminished intrauterine growth, preeclampsia, and eclampsia (17, 20). Given these associations, we sought to understand how IAV infection alters the maternal microbiome during pregnancy. In non-pregnant humans, H1N1 infection is associated with reduced microbial diversity, and distinct taxonomic shifts relative to healthy controls and COVID-19-infected patients (21). These shifts include reduced anaerobic, butyrate-producing bacteria from families such as *Lachnospiraceae* and *Ruminococcaceae*, alongside enrichment of *Enterococcus, Prevotella, Finegoldia,* and *Peptoniphilus* (21). Similarly, IAV infection in non-pregnant mice has been associated with disruption of the intestinal mucosal layer and dysbiosis of the cecal and intestinal microbiome, including increased Proteobacteria and reduced segmented filamentous bacteria and *Lactobacillus* (22–24). Changes in microbiota composition following IAV infection in humans and animal models have predominantly been characterized using 16S rRNA gene sequencing, which provides only low taxonomic resolution (25). Shotgun metagenomic sequencing allows more accurate estimation of changes in bacterial diversity, provides species-level taxonomic resolution, and enables detection of gut microbial genes, providing predictive functional and metabolic profiling of the microbiota community (25). While few studies have performed shotgun metagenomic sequencing in the context of IAV infection, one report identified the microbial metabolite indole-3-propionic acid as protective against IAV infection in nonpregnant mice (25). However, it remains unknown whether IAV infection during pregnancy alters not only the gut microbiome but also its associated functional and metabolic profiles.

Central to these microbial functions is the intestinal barrier, which prevents microbes and luminal substances from entering the internal environment while also regulating nutrient absorption and water (26, 27). Increased intestinal permeability promotes translocation of bacterial products, such as Gram-negative lipopolysaccharide (LPS) and mucosa-adherent segmented filamentous bacteria, into systemic circulation, which has been implicated in a range of pathologies (27). Increased intestinal permeability often co-occurs with intestinal inflammation and is hallmarked by the disruption of tight junction organization, as well as epithelial oxidative stress and mitochondrial dysfunction (27). During pregnancy, maternal LPS exposure reduces placental weight and increases placental inflammation and damage (28, 29). Notably, IAV infection in non-pregnant mice is associated with intestinal inflammation, impaired intestinal barrier function, reduced short-chain fatty acids (SCFA) concentrations, and gut dysbiosis, increasing susceptibility to enteric pathogen translocation and pulmonary bacterial superinfections (22, 30). Whether IAV infection functionally alters the gut microbiome and intestinal environment during pregnancy has not been previously studied.

Using an outbred pregnant mouse model with semi-allogeneic fetuses, we previously showed that 2009 H1N1 infection causes maternal morbidity, fetal growth restriction, and developmental delays (1). Infection also induced placental damage and inflammation, despite the absence of infectious virus in the placenta (1). The gut-lung axis is increasingly recognized as a route of communication between mucosal sites during infection, and the maternal microbiome helps regulate pregnancy outcomes and immune function. We examined how IAV infection during pregnancy impacts intestinal immunity, barrier function, and microbiome function, and whether antiviral treatment could mitigate the effects of infection on maternal and fetal outcomes. Here, we show that H1N1 infection in pregnant mice induces epithelial barrier disruption and colonic inflammation, characterized by dysregulated *γ*δ T cell function and increased bacterial translocation. These changes were accompanied by pulmonary inflammation, gut dysbiosis, and associated metabolic alterations, highlighting a previously uncharacterized intestinal-mediated consequence of H1N1 infection during pregnancy. Early oseltamivir administration mitigated changes to the microbiome metabolic function and normalized colon length and intestinal corticosterone; however, treatment only partially reversed changes in *γ*δ T cell function and the intestinal epithelial barrier, indicating that gut disruption persists despite reduced pulmonary viral replication. Together, these findings highlight a previously uncharacterized gut-mediated consequence of H1N1 infection during pregnancy and that antiviral treatment reverses the effects of infection on the gut microbiome and fetal development, but not on intestinal immunity.

## Results

### H1N1 infection during pregnancy induces maternal morbidity and pulmonary T-cell-mediated inflammation

Earlier work has demonstrated that maternal IAV infection increases maternal morbidity and fetal growth restriction, leading to reduced offspring body mass and developmental delays that persist through weaning (1). Consistent with previous reports, pregnant dams intranasally inoculated with 2009 H1N1 exhibited morbidity, characterized by reduced body mass gain (**Figure 1A**) and decreased rectal temperature (**Figure 1B**). As previously described (1), adverse pregnancy outcomes, including reduced fetal mass (**Figure 1C**), also were observed at 6 days post-infection (dpi). At this time point, infectious virus was detected in the lungs (**Figure 1D**), along with significantly greater pulmonary induction of 37 of 46 measured cytokines and chemokines, including IFN⍺, IFNγ, TNF, and IL-6, compared with mock-infected dams (**Figure 1E**). Given the elevated inflammatory cytokine responses, we next characterized pulmonary T cell populations by flow cytometry to identify the cellular responses. H1N1-infected dams exhibited a lower percentage of CD4+ T cells but a greater percentage of IFNγ-producing CD4+ T cells (Th1), IL-17-producing CD4+ T cells (Th17), and differentiated CX3CR1+ CD4 T cells, indicating a shift toward a mixed Th1/Th17 effector phenotype (**Figure 1F**). By comparison, H1N1-infected dams did not differ from mock-infected dams in the percentage of total CD8+ T cells but exhibited an increased percentage of GZB+ CD8 T cells (cytotoxic), IFNγ-producing CD8+ T cells (Tc1), IL-17-producing CD8+ T cells (Tc17), and CX3CR1+ CD8 T cells, suggesting a shift toward cytotoxic, terminally differentiated effector CD8+ T cells in the lungs (**Figure 1G**). Given the elevated pulmonary concentrations of T cell-recruiting chemokines CCL3, CCL4, and CCL5, we next examined γδ T cells. H1N1-infected dams exhibited an overall increase in the percentage of total γδ T cells (**Figure 1H**) with increased IFNγ-producing γδ T cells (**Figure 1I**), but decreased IL17-producing γδ T cells (**Figure 1J**). H1N1-infected dams also exhibited a greater percentage of pulmonary macrophages at 6 dpi than mock-infected dams (**Figure 1K**). These results indicate that H1N1 infection during pregnancy drives a robust pulmonary inflammatory response, characterized by elevated cytokine and chemokine production, increased IFNγ- and IL17-producing CD4+ and CD8+ T cells, and overall expansion of γδ T cells and macrophages.

**Figure 1.**
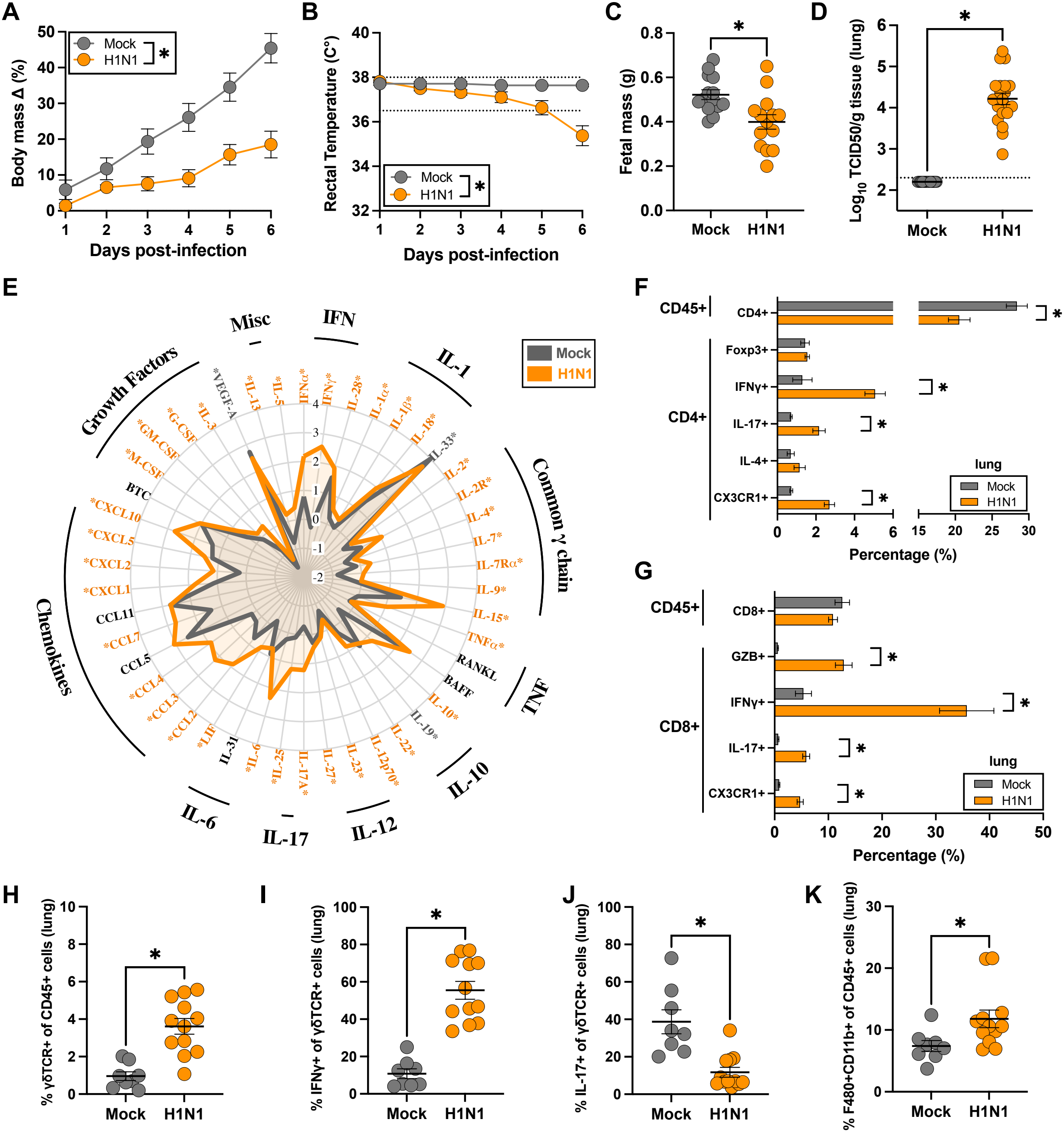
Maternal H1N1 infection causes adverse pregnancy outcomes and pulmonary inflammation in dams. Outbred CD1 dams at embryonic day (E) 10 were intranasally inoculated with media (mock; n= 8) or 10^3^ TCID50 of 2009 H1N1 (H1N1; n=12). (**A**) Body mass and (**B**) rectal temperature were recorded daily until tissue collection at 6 days post-infection (dpi). (**C**) In a subset of dams, six fetuses were collected at 6 dpi, and individual weights were recorded. (**D**) Infectious virus was measured in homogenized lung tissue by TCID50. (**E**) Cytokines were multiplexed and measured by Luminex in lung homogenates. Analyte concentrations, normalized by total protein, were log10 transformed and shown in a radar plot, and groups were compared using a two-sided Welch’s unequal variance t-test (*, p < 0.05). (**F**) The left lung lobe was used for immunophenotyping by flow cytometry. Bar plot showing the percentage of CD4+ among CD45+ cells, and the percentage of Foxp3+, IFNγ+, IL-17+, IL-4+, and CX3CR1+ among CD4+ T cells. (**G**) Bar plot showing the percentage of CD8+ among CD45+ cells, and the percentage of GZB+, IFNγ+, IL-17+, and CX3CR1+ among CD8+ T cells. (**H**) Percentage of γδ T cells among CD45+ cells and (**I**) IFNγ+ and (**J**) IL-17+ among γδ T cells. (**K**) Percentage of macrophages (F480+CD11b+) among CD45+ cells. Individual mice are indicated by symbols with the mean ± standard error from two independent replications (n = 13-20 mice/group). Significant differences (p < 0.05) were determined by a two-tailed unpaired t-test and are indicated by an asterisk (*).

### H1N1 infection in pregnant dams functionally alters the gut microbiome and virome

In pregnant mice, infection with a mouse-adapted H3N2 strain (X31), which contains the internal gene segments of laboratory-adapted A/Puerto Rico/8/34 (H1N1), significantly alters the dam gut microbiome composition using 16S sequencing (31). However, the impact of pandemic IAV H1N1 infection on microbiome-encoded functions remains unknown, a critical gap in understanding how the microbiome contributes to adverse maternal and offspring outcomes. Using metagenomics sequencing, we show in two independent mouse cohorts that 2009 H1N1 infection significantly altered gut microbiome function at 6 dpi, including bacterial protein families (Pfams) in Cohort 1 (PERMANOVA P=0.001, **Figure 2A**) and in Cohort 2 (P=.048, **Figure 2B**) and bacterial-encoded pathways (MetaCyc; Cohort 1 P=0.019, **Figure 2C**; Cohort 2 P=0.003, **Figure 2D**). Overall, we detected significant changes (ANCOMBC P<0.05) in the abundance of 931 Pfams that were consistent across both cohorts (560 increased in both, 371 decreased in both; **Table S1**). We observed significantly increased LPS biosynthesis, including PF03331 (LpxC) (**Figure 2E**), the first committed step in LPS production, and 13 additional biosynthetic and transport genes (**Figure S1A**). A previous study reported a significant increase in LPS-binding protein 7 dpi in IAV-infected non-pregnant mice (30). In addition to LPS biosynthesis, we observed a significant increase in 18 genes involved in aerobic respiration (**Figure S1B**), including PF01654 (Cytochrome *bd* oxidase) (**Figure 2F**). An enrichment of aerobic respiration genes, most strongly terminal oxidases, in the gut microbiome is a hallmark response to intestinal inflammation (32). Finally, we observed a significant increase in K06131 (Cardiolipin synthase A/B) (**Figure 2G**), which is involved in producing bacterial cardiolipin, a potent pro-inflammatory lipid (33).

**Figure 2.**
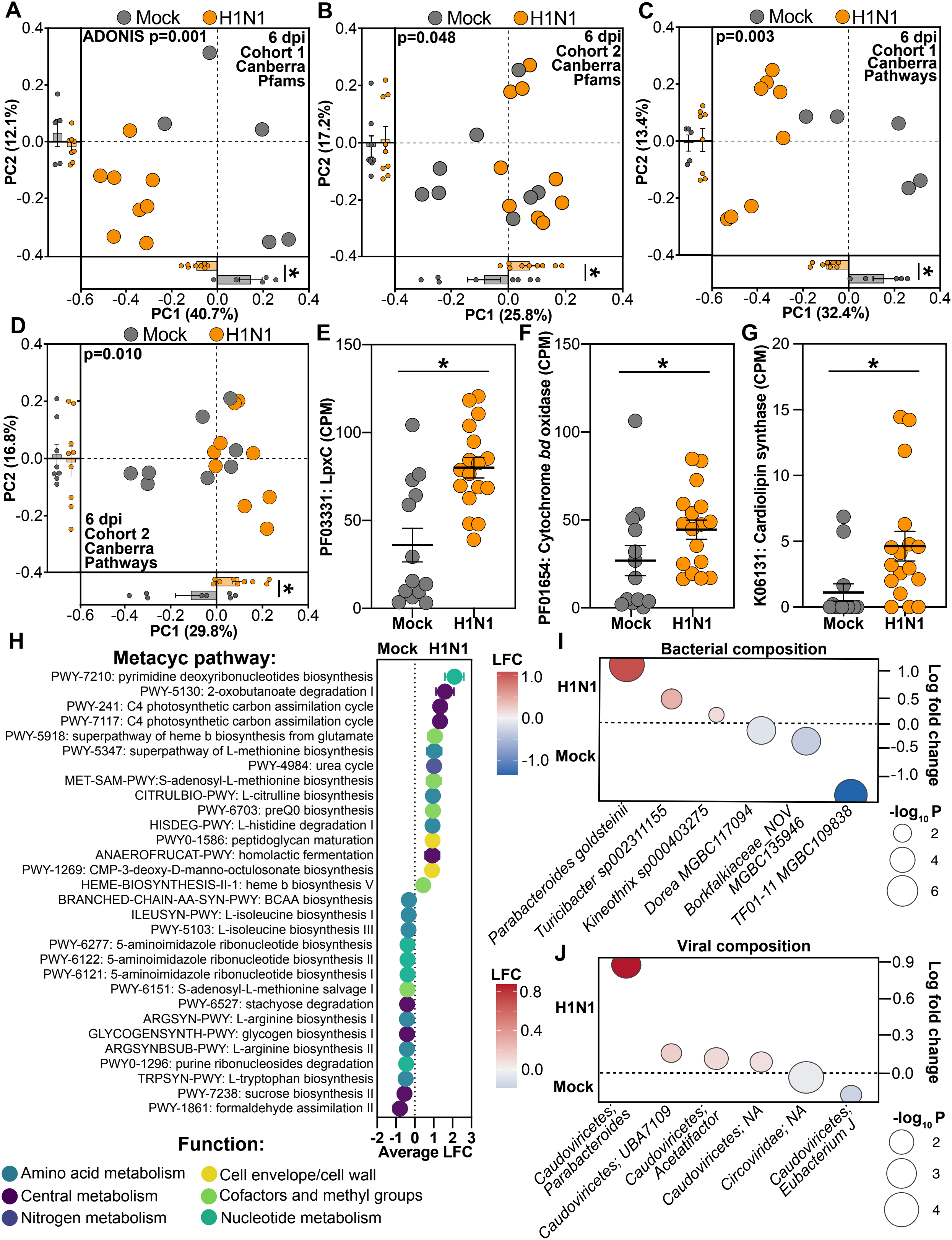
Maternal H1N1 infection alters the gut ecosystem in pregnant mice. Using fecal samples collected at 6 days post infection (dpi) from mock- or H1N1 infected dams, **(A-D)** Canberra PCoA of **(A-B)** bacterial Pfams and **(C-D)** Metacyc pathways in the **(A,C)** the first and **(B,D)** second independent experimental replicates. **(E-G)** Abundances expressed in copies per million of **(E)** PF03331, **(F)** PF01654, and **(G)** K06131 in both replicates. **(H)** Average log fold change of Metacyc pathways that were significantly different (p<0.05) in both replicates. **(J)** Bacterial and **(I)** viral species that were significantly different in both cohorts (p<0.05). Plotted are log fold changes and p-values from replicate 1. (A,B,C,D) Significant clustering determined via PERMANOVA (E,F,G,H,I,J). Significant features determined via ANCOMBC. *<0.05

Extending these gene-level findings to metabolic pathways, we detected significant changes in the abundance of 30 MetaCyc pathways that were consistent across both cohorts (15 increased in both, 15 decreased in both; **Figure 2H**). Consistent with changes in individual function genes, H1N1 infection significantly increased the abundance of the LPS biosynthetic pathway (PWY-1269). We also observed a significant decrease in almost all differential amino acid biosynthetic pathways, including the branched-chain amino acid super pathway (BRANCHED-CHAIN-AA-SYN-PWY), isoleucine (ILEUSYN-PWY, PWY-5103), arginine (ARGSYN-PWY, ARGSYNBSUB-PWY), and tryptophan (TRPSYN-PWY). Consistent significant compositional changes (ANCOMBC P<0.05) across both cohorts included an increase in four species, including *Parabacteroides goldsteinii* and *Turicibacter spp.*, and a decrease in 16 species, primarily members of the class Clostridia **(Figure 2I**). Beyond bacterial analysis, taxonomic profiling of the virome revealed consistent changes in the abundances of seven viruses, including a significant increase in a temperate *Parabacteroides*-targeting phage and the loss of two eukaryotic viruses, both belonging to the Arfiviricetes class containing *Circoviridae* (**Figure 2J**). These results show that H1N1 infection during pregnancy shifts the gut microbiome towards a more pro-inflammatory functional profile across independent cohorts, with increased abundance of genes for LPS biosynthesis, aerobic respiration, and cardiolipin synthesis, decreased amino acid biosynthesis pathways, and a loss of Clostridia species.

### H1N1 infection during pregnancy induces colonic inflammation and epithelial barrier dysfunction

To determine whether the gut microbiome changes were related to disease severity, we correlated microbial functional pathways with measures of morbidity, including body mass area under the curve (AUC), rectal temperature AUC, and lung viral titer. In total, we identified 124 significant correlations between microbiome functions and IAV morbidity measures. Of these, 20 pathways also were significantly different between mock- and H1N1-infected dams (**Figure 3A)**. Fourteen pathways enriched in H1N1-infected dams positively correlated with lung viral titer and negatively associated with body mass and rectal temperature AUC. Lung viral titers were significantly (p_adj_<0.05) negatively correlated with multiple pathways that function in carbohydrate biosynthesis (GLYCOGENSYNTH-PWY, PWY-7238, PWY-6527) and positively correlated with amino acid biosynthesis (PWY-5347, MET-SAM-PWY, CITRULBIO-PWY, PWY-4894), nucleotide metabolism (PWY-7210, PWY-6703) and central metabolism (ANAEROFRUCAT-PWY), among others. Conversely, rectal temperature AUC was positively correlated with carbohydrate synthesis (GLYCOGENSYNTH-PWY, PWY-7328, PWY-6527) and negatively correlated with amino acid biosynthesis (PWY-5347, MET-SAM-PWY, PWY-4894), cofactor biosynthesis (HEME-BIOSYNTHESIS-II-1), and central metabolism (ANAEROFRUCAT-PWY). Body mass AUC also was negatively correlated with amino acid biosynthesis (CITRULBIO-PWY, PWY-4894).

**Figure 3.**
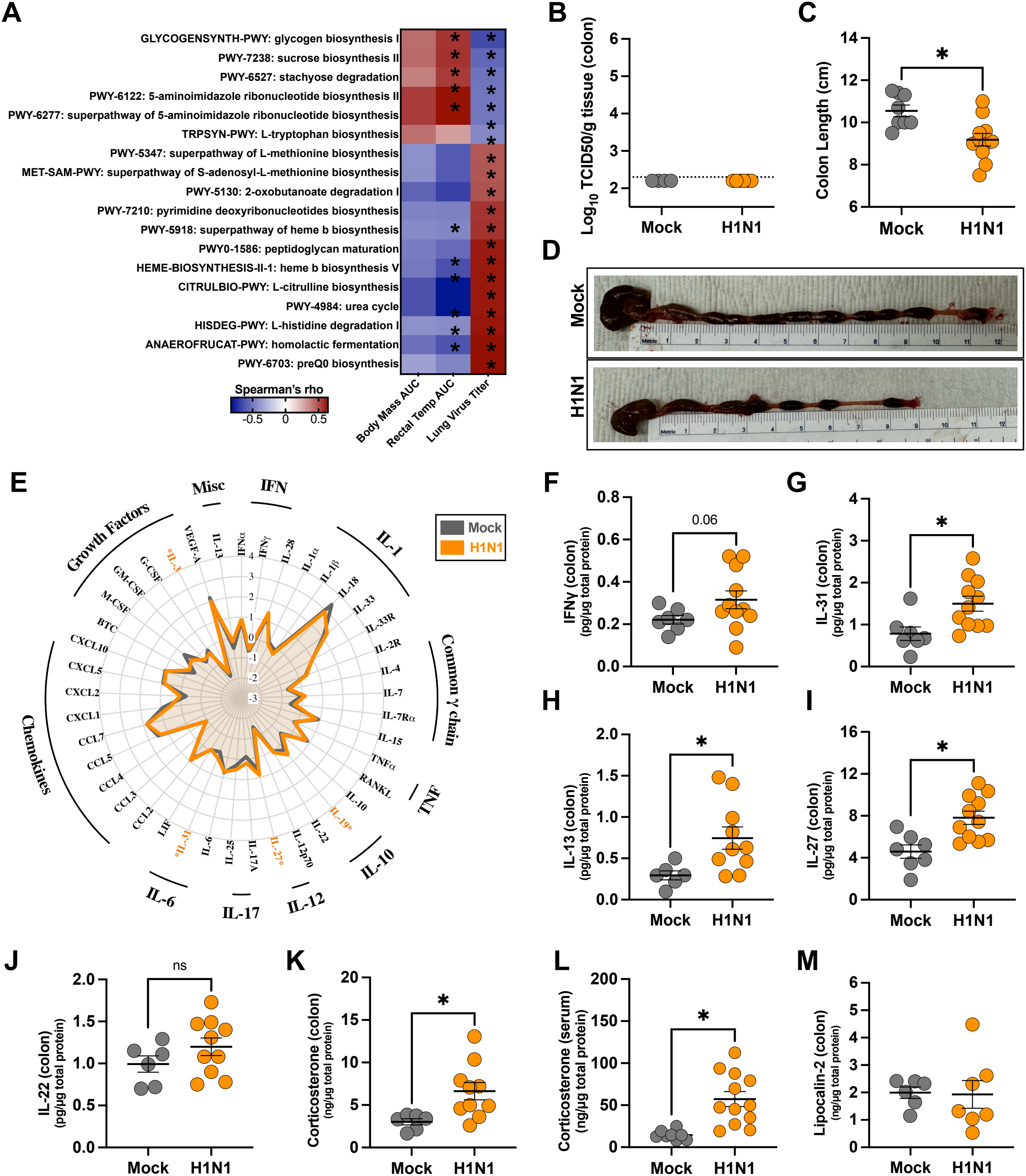
Pregnant dams exhibit colonic inflammation following H1N1 infection. Outbred CD1 dams at embryonic day (E) 10 were intranasally inoculated with media (mock; n= 8) or 10^3^ TCID50 of 2009 H1N1 (H1N1; n=11). Serum and tissues were collected at 6 days post-infection (dpi). (**A**) Spearman correlation of microbial functional pathways with measures of morbidity. (**B**) Infectious virus was measured in colon homogenates by TCID50. (**C**) At 6 dpi, colon length was measured, with (**D**) representative images from mock- and H1N1-infected dams shown. (**E**) Cytokines were multiplexed and measured by Luminex in colon homogenates. Analyte concentrations, normalized by total protein, were log10 transformed and shown in a radar plot and groups were compared using a two-sided Welch’s unequal variance t-test (*, p < 0.05). Individual cytokine concentrations for (**F**) IFN*γ*, (**G**) IL-31, (**H**) IL-13, (**I**) IL-27, and (**J**) IL-22 are shown. Corticosterone concentrations were measured in (**K**) colon homogenates and (**L**) serum by ELISA. (**M**) Lipocalin-2 was also measured in colon homogenates by ELISA. Individual mice are indicated by symbols with the mean ± standard error from two independent replications (n = 8-11 mice/group). Significant differences (p < 0.05) were determined by a two-tailed unpaired t-test and are indicated by an asterisk (*).

Because microbes are essential for maintaining intestinal homeostasis, and these microbiome changes were associated with measures of morbidity, we next assessed whether H1N1 infection during pregnancy also causes intestinal inflammation and barrier disruption. Consistent with reports that H1N1 infection predominantly replicates in the respiratory tract (34, 35), infectious virus was not detected in the small (**Figure S2A**) or large intestine (**Figure 3B**), despite the observed gut microbiome alterations. While virus was not observed in the colon, H1N1-infected dams exhibited decreased colon length (i.e., a marker of inflammation (30)) compared to mock-infected dams (**Figure 3C-D**). To determine whether these morphological changes were associated with local inflammation, we profiled 48 cytokines and chemokines in colonic tissue, of which 41 were detectable (**Figure 3E**). Among these, colonic tissue from H1N1-infected dams showed a non-significant increase in IFNγ (**Figure 3F**) and a significant increase in IL-31 (**Figure 3G**), which is upregulated in inflammatory bowel disease (36). H1N1-infected dams also exhibited significantly increased IL-13 concentrations, a cytokine previously shown to disrupt intestinal epithelial barrier integrity by inducing epithelial apoptosis and to be elevated in ulcerative colitis (37) (**Figure 3H**). IL-27 (**Figure 3I**), a cytokine previously shown to have a critical antiviral role at the maternal-fetal interface during Zika virus infection (38), was elevated in H1N1-infected dams. Within the intestine, IL-27 plays contradictory roles in inflammatory bowel disease, displaying both protective and proinflammatory effects that may also mediate intestinal epithelial barrier protection (39); however, IL-22, a dominant cytokine critical for epithelial regeneration (40), was not altered (**Figure 3J**). Given that glucocorticoids have been shown to modulate mucosal immune responses and epithelial repair (41), we examined corticosterone concentrations in colonic tissue. H1N1-infected dams had greater colonic and systemic corticosterone concentrations than mock-infected dams (**Figure 3K-L**). Despite these pronounced changes in the colon, Lipocalin-2, a marker of neutrophilic inflammation, was not significantly altered in the colon of H1N1-infected dams (**Figure 3M**). These findings suggest that H1N1 infection during pregnancy promotes colonic inflammation and epithelial barrier disruption that are not driven by neutrophil infiltration and are accompanied by elevated stress steroids and an inadequate reparative response to counterbalance these changes.

Immune crosstalk between the respiratory and intestinal mucosa plays an essential role in host defense against respiratory viral infections (42). Previous work has shown that lung-derived CCR9+ CD4+ T cells recruited to the small intestine mediate intestinal injury and alterations in the microbiota via IFNγ production (43). In our model, CD4+ T cells in the small intestine showed a consistent trend toward increased frequency in H1N1-infected dams, including CCR9+ CD4+ T cells, although these differences did not reach statistical significance (**Figure S2B)**. CD8+ T cell subsets, as well as macrophage and γδ T cell populations, in the small intestine also showed no significant differences between mock- and H1N1-infected dams (**Figure S2C-D**). We therefore focused on characterizing T cell subsets within the large intestine. As in the small intestine, we observed few differences between mock- and H1N1-infected dams in CD4+ and CD8+ immune cells in the large intestine (**Figure 4A-B**). γδ T cells play a critical role in mucosal immunity, regulating epithelial barrier integrity and local immune surveillance, and directly interact with the intestinal microbes (44, 45). H1N1-infected dams exhibited a significantly greater percentage of total γδ T cells than mock-infected dams (**Figure 4C**); however, the percentage of IFNγ+ and IL17+ γδ T cells decreased in H1N1-infected dams (**Figure 4D-E**). Similarly, the percentage of CCR9+ γδ T cells, i.e., expressing a gut-homing marker, was reduced in H1N1-infected dams compared with mock-infected dams (**Figure 4F**). Macrophages are critical for intestinal homeostasis and have been implicated as drivers of inflammation (46). Macrophage percentages in the large intestines of H1N1-infected dams were comparable to those in mock-infected dams (**Figure S3A**); however, CX3CR1+ macrophages were increased in H1N1-infected dams (**Figure 4G**). These findings suggest that although H1N1 infection increased the total percentage of γδ T cells in the large intestine, this expanded population showed reduced cytokine production and diminished gut-homing capacity.

**Figure 4.**
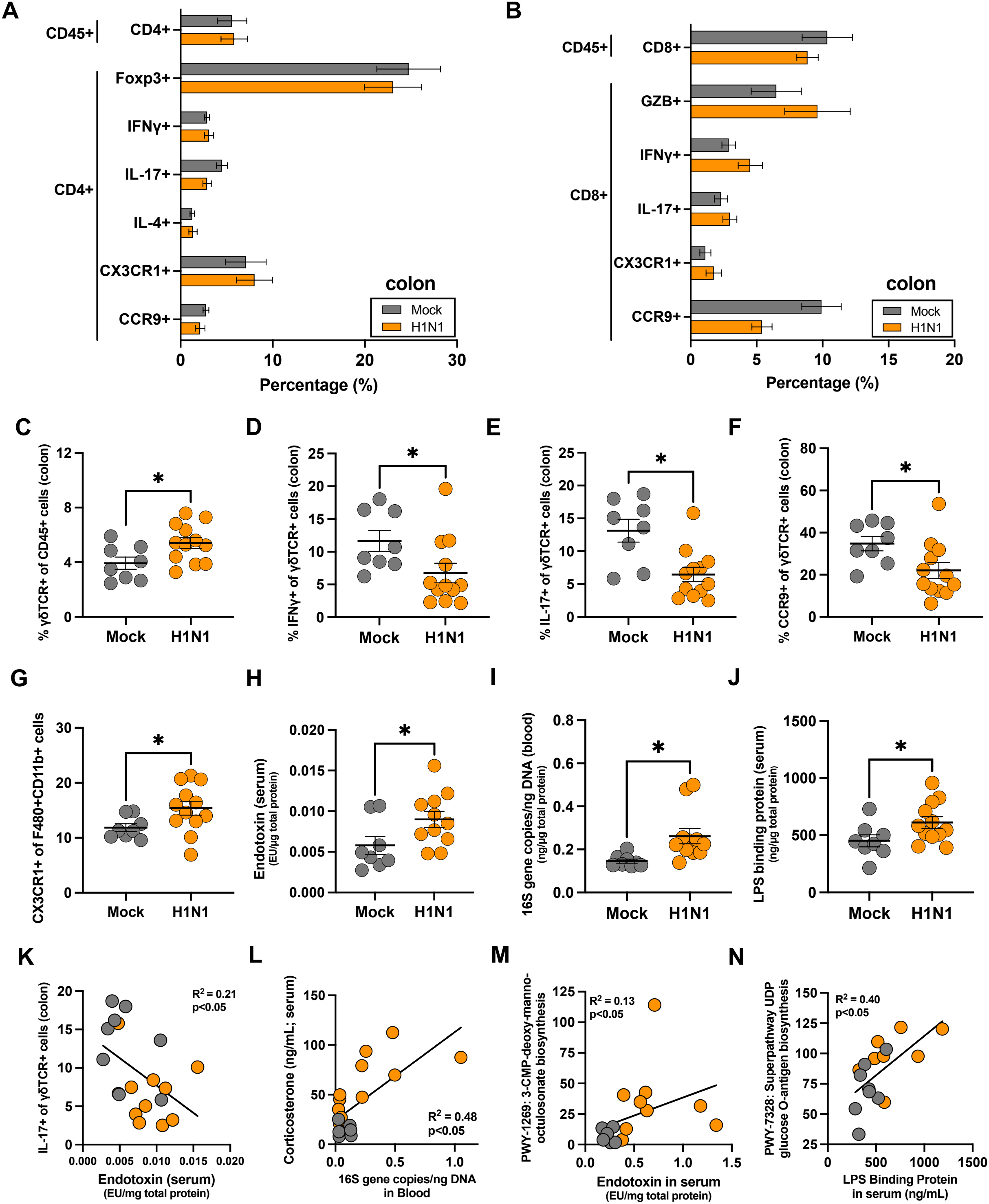
Maternal H1N1 infection impacts colonic immune cells and barrier function in dams. Outbred CD1 dams at embryonic day (E) 10 were intranasally inoculated with media (mock; n= 8) or 10^3^ TCID50 of 2009 H1N1 (H1N1; n=12). Serum and tissues were collected at 6 days post-infection (dpi). A portion of the colon was used for immunophenotyping by flow cytometry. Bar plot showing the percentage of (**A**) CD4+ or (**B**) CD8+ among CD45+ cells, and the percentage of Foxp3+ or GZB+, IFNγ+, IL-17+, IL-4+, CX3CR1+, and CCR9+ among CD4+ or CD8+ T cells. (**C**) Percentage of γδ T cells among CD45+ cells and (**D**) IFNγ+, (**E**) IL-17+, (**F**) CCR9+ among *γ*δ T cells. (**G**) Percentage of CX3CR1+ macrophages (F480+cd11b+) among CD45+ cells. (**H**) Endotoxin was also analyzed in serum by Pierce Chromogenic Endotoxin Quantification. (I) 16S gene copies measured in DNA extracted from whole blood and normalized to the total amount of DNA per sample. (J) LPS-binding protein was measured by ELISA. Individual mice are indicated by symbols, with the mean ± standard error from three independent replications (n = 13-20 mice/group). Significant differences (p < 0.05) were determined by a two-tailed unpaired t-test and are indicated by an asterisk (*). (**K-N**) Correlations between markers of intestinal permeability and host or microbial measures in mock-infected (grey) and H1N1-infected (orange) mice at 6 dpi. Correlation between (**K**) serum corticosterone and 16S rRNA gene copies per ng DNA in blood, (**L**) frequency of IL-17+ cells among colonic γδ T cells and serum endotoxin, (**M**) superpathway of UDP-glucose derived O-antigen building block biosynthesis and serum LPS-binding protein, (**N**) superpathway of CMP-3-deoxy-D-manno-octulosonate biosynthesis and endotoxin. Each symbol represents an animal, and lines show simple linear regression.

Intestinal γδ T cells help maintain barrier function, and mice deficient in these cells exhibit increased intestinal mucosal permeability and increased susceptibility to dextran sulfate sodium-induced colitis (44, 47). Given that H1N1-infected dams exhibited an overall increase in γδ T cells with reduced function, we evaluated three measures of intestinal barrier permeability. H1N1-infected dams showed increased endotoxin in the serum (**Figure 4H**). This was further supported by increased 16S gene copies/ng DNA in the blood (**Figure 4I**) and LPS-binding protein (**Figure 4J**) in the serum of H1N1-infected dams at 6 dpi. Morbidity measures, pulmonary and colonic immune populations, and colonic cytokines each correlated with markers of intestinal permeability (**Figure S3B**). Systemic corticosterone was inversely correlated with 16S gene copies in the blood (**Figure 4K**; R^2^=0.48). The percentage of IL17+ γδ T cells in the colon was inversely correlated with serum endotoxin (**Figure 4L**; R^2^=0.21), consistent with a role for cytokine-producing γδ T cells in maintaining barrier function. Because the gut microbiome is a rich source of LPS, we correlated serum LPS-associated measurements with the abundance of LPS biosynthesis pathways in the gut. PWY-7328 (Superpathway UDP glucose O-antigen biosynthesis) was significantly positively correlated with serum LBP concentration (**Figure 4M),** 16S gene copies (**Figure S3C**), and endotoxin concentration (**Figure S3D**), while PWY-1269 (3-CMP-deoxy-manno-octulosonate biosynthesis) was significantly positively correlated with serum endotoxin concentration (**Figure 4N**) and 16S gene copies (**Figure S3E**). Together, these data highlight that H1N1 infection during pregnancy compromises gut barrier integrity in the absence of intestinal viral replication, with impaired colonic γδ T-cell function and increased microbial LPS production both associated with bacterial translocation.

### Oseltamivir treatment reduces H1N1-induced maternal morbidity and fetal growth restriction but does not fully resolve pulmonary inflammation

To determine whether antiviral treatment could mitigate altered mucosal immunity and intestinal barrier function during maternal H1N1 infection, pregnant dams were intranasally inoculated with H1N1 and treated with oseltamivir (OST) or vehicle (Veh) from 2 dpi until tissue collection at 6 dpi. H1N1-infected dams treated with OST exhibited improved body mass gain compared to Veh-treated H1N1-infected dams (**Figure 5A**). However, body mass gain in OST-treated dams still remained significantly reduced compared to mock-infected dams. Unlike Veh-treated H1N1-infected dams, OST-treated dams did not exhibit a drop in rectal temperature, similar to the mock-infected dams (**Figure 5B**). OST treatment also increased the 6 dpi masses of fetuses from H1N1-infected dams to masses comparable with mock-infected dams (**Figure 5C**). OST-treated dams had reduced pulmonary virus titers as compared with Veh-treated H1N1-infected dams (**Figure 5D**). When examining cytokines and chemokines in lung tissue, both OST-treated (39/41 analytes induced) and Veh-treated (39/41 analytes induced) H1N1-infected dams displayed a broad pro-inflammatory pattern relative to the mock controls, including robust induction of IFNα, IFNγ, IL-17a, IL-6, and monocyte-recruiting chemokines such as CCL2, CCL3, and CCL4 (**Figure 5E**). Although the percentage of total CD4+ T cells was not affected by either infection or antiviral treatment (**Figure 5F**), the elevated percentages of IFNγ+ CD4+ T cells (Th1; **Figure 5G**) and CX3CR1+ CD4+ T cells (**Figure 5H**), but not IL17+ CD4+ T cells (**Figure 5I**), in H1N1-infected dams were blunted by treatment with OST. There was no effect of either infection or antiviral treatment on the percentage of Foxp3+ or IL4+ CD4+ T cells (**Figure S4A-B**). Neither the percentage of pulmonary CD8+ T cells nor the percentage of IL17+ CD8+ T cells was affected by either infection or antiviral treatment in dams (**Figure 5J and Figure S4C**). H1N1-infected dams showed increased percentages of GZB+ CD8+ cytotoxic T cells (**Figure 5K**) and IFNγ+ CD8+ T cells (**Figure 5L**); however, both remained elevated in OST-treated dams compared with mock-infected dams. While infection increased the frequencies of CX3CR1+ CD8+ T cells, OST treatment did not fully reverse this effect in infected dams (**Figure 5M**). γδ T cells were responsive to antiviral treatment, in that the increased percentage of total pulmonary γδ T cells in H1N1-infected dams was reversed by OST treatment (**Figure 5N**). In contrast, OST treatment of H1N1-infected dams did not reverse the effects of H1N1 on frequencies of IFNγ-producing, IL-17-producing, or CXCR1+ γδ T cells **(Figure 5O-P** and **Figure S4D).** Similar percentages among groups were also observed in total pulmonary macrophages and CX3CR1+ macrophages (**Figure S4E-F**). Notably, H1N1-infected dams showed an increased percentage of dendritic cells, which was reduced by OST treatment (**Figure 5Q**). Together, these results highlight that while OST reduced pulmonary virus titers, it was not sufficient to completely mitigate all pulmonary inflammation.

**Figure 5.**
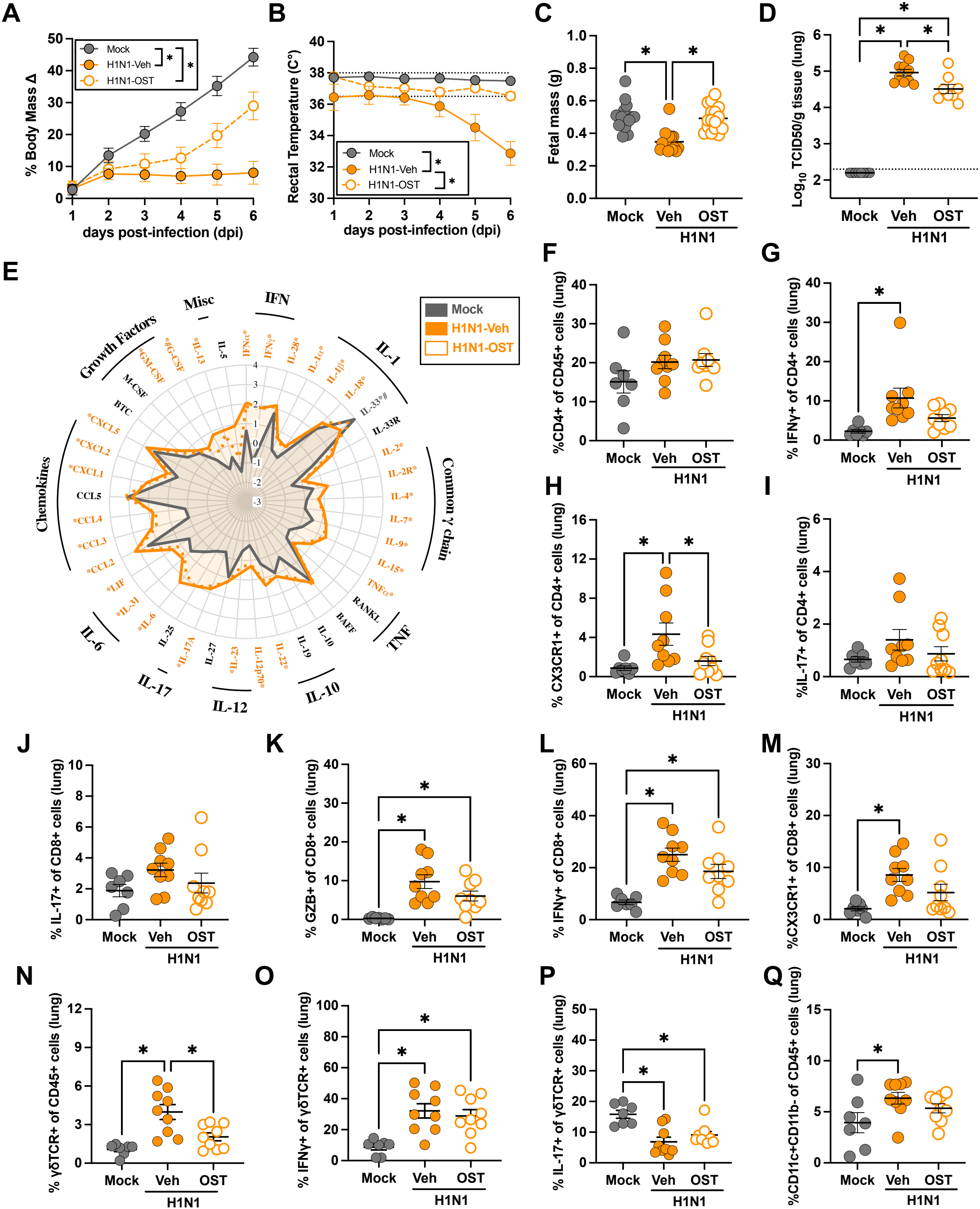
Oseltamivir treatment of H1N1-infected dams reduces maternal morbidity, improves fetal outcomes, but does not eliminate pulmonary inflammation. Outbred CD1 dams at embryonic day (E) 10 were intranasally inoculated with media (mock; n= 8) or 10^3^ TCID50 of 2009 H1N1 (H1N1) and treated with the antiviral oseltamivir (OST; n=9) or vehicle (Veh; n=10). (A) Body mass and (B) rectal temperature were recorded daily until tissue collection at 6 days post-infection (dpi). (C) In a subset of dams, six fetuses were collected at 6 dpi, and individual weights were recorded. (D) Infectious virus was measured in homogenized lung tissue by TCID50. (E) Cytokines were multiplexed and measured by Luminex in lung homogenates. Analyte concentrations, normalized by total protein, were log10 transformed and shown in a radar plot. Welch’s t-test was applied for statistical testing within each comparison; *mock vs Veh-H1N1, # Veh-H1N1 vs H1N1-OST, adjusted P <0.05. (F-Q) The left lung lobe was used for immunophenotyping by flow cytometry (mock n=7, veh=9, OST=9). (F) Percentage of CD4+ among CD45+ cells, and the percentage of (G) IFNγ+, (H) IL-17+, and (I) CX3CR1+ among CD4+ T cells. (J) Percentage of GZB+, (K) IFNγ+, (L) IL-17+, and (M) CX3CR1+ among CD8+ T cells. (N) Percentage of *γ*δ T cells among CD45+ cells, and the percentage of (O) IFN*γ*+ and (P) IL-17+ among *γ*δ T cells. (Q) Percentage of dendritic cells (CD11c+CD11b+) among CD45+ cells. Individual mice are indicated by symbols with the mean ± standard error from three independent replications. Significant differences (p < 0.05) were determined by a one-way ANOVA with multiple comparisons and are indicated by an asterisk (*).

### Oseltamivir treatment ablates the functional impact of H1N1 infection on the gut microbiome

To determine whether OST could mitigate functional changes in the gut microbiome induced by H1N1 infection, we collected fecal samples at 6 dpi from mock-infected and H1N1-infected dams treated with either OST or Veh. OST treatment significantly altered microbiome function, measured by differences in the overall pool of Pfams (P=0.053; **Figure 6A**) and Metacyc pathways (P=0.033; **Figure 6B**), compared with H1N1-infected dams treated with Veh. A total of 502 Pfams (**Figure 6C)** and 11 pathways (**Table S2**) were significantly altered by treatment with OST. Compared with the significant changes in microbiome function induced by H1N1 infection **(Figure 2E-H),** OST treatment reversed the impact of infection on the microbiome, resulting in a configuration indistinguishable from mock-infected dams (Pfams P=0.229; pathways P=0.236, **Figure 6D,E**). OST treatment completely reversed the modulation of individual functional features by H1N1 infection (ANCOMBC q<0.05; **Figure 6F-H**). Treatment with OST reversed the significant modulation of 228 Pfams (**Figure 6F**), including those functioning in nitrate respiration (PF02350, PF02335, PF03264), a functional signature of intestinal inflammation (48). OST administration also reversed the impact of H1N1 infection on functional pathways, including polyamine biosynthesis (**Figure 6G)**, which are transiently elevated in the serum of IAV-infected mice (25). Finally, 35 KEGG orthologs involved in central and amino acid metabolism, DNA repair and replication, transport systems, and membrane biosynthesis, including LPS (K03270; **Figure 6H**) were reversed by OST administration to infected dams. Collectively, OST treatment mitigated the impact of H1N1 infection on gut microbiome function, including those related to intestinal inflammation or previously reported functional signatures in IAV infection.

**Figure 6.**
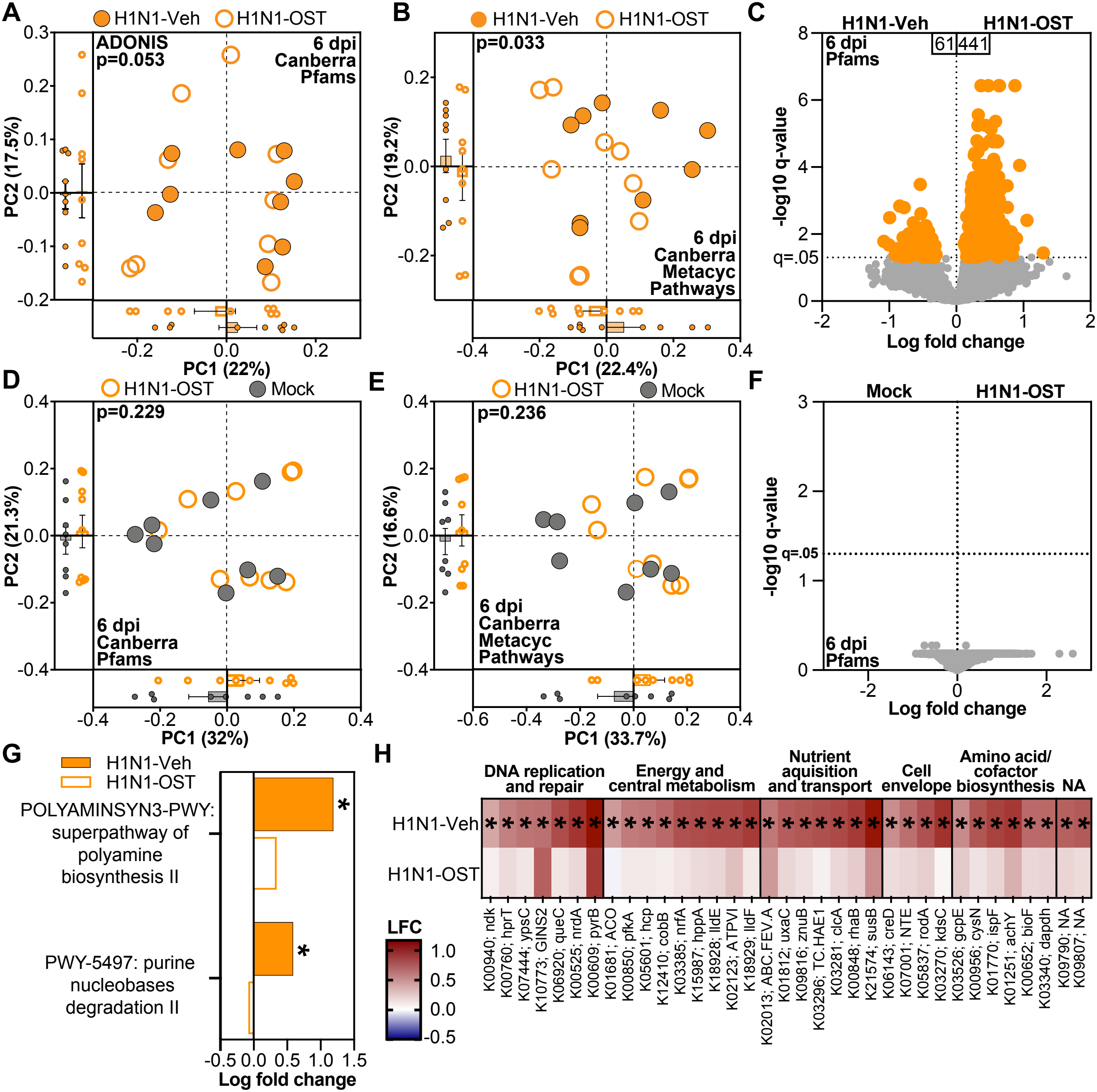
Treatment of H1N1-infected dams with oseltamivir (OST) reverses the functional impacts of H1N1 infection on the gut microbiome. Using fecal samples collected at 6 days post infection (dpi) from mock-infected and H1N1-infected dams that received either vehicle (Veh) or OST, **(A,B)** Canberra PCoA of **(A)** bacterial Pfams and **(B)** Metacyc pathways in H1N1-infected dams with and without OST treatment. **(C)** Differential Pfams in H1N1-infected dams treated with OST compared to H1N1-infected dams without OST. **(D,E)** Canberra PCoA of **(D)** bacterial Pfams and **(E)** Metacyc pathways in H1N1-infected dams with OST and mock controls. **(F)** Differential Pfams H1N1-infected dams to mock controls. **(G)** Log fold change of significant Metacyc pathways and **(H)** KOs in H1N1-infected dams treated with and without OST compared to mock controls. (A,B,D,E) Significant clustering determined via PERMANOVA. (C,F,G,H) Significance determined via ANCOMBC. *<0.05.

### Oseltamivir treatment partially resolves colonic immune dysregulation and intestinal barrier dysfunction following H1N1 infection

Because OST had a greater impact on H1N1-induced microbiome dysfunction than on pulmonary inflammation, we next determined whether OST could mitigate H1N1-induced intestinal barrier disruption and inflammation. Both systemically and in the colon, OST treatment normalized corticosterone, returning concentrations to those of mock-infected dams (**Figure 7A-B**). Consistent with observations in the lungs, OST treatment of H1N1-infected dams did not reverse infection-induced increases in colonic inflammation. We profiled 48 cytokines and chemokines in colonic tissue, of which 36 were detectable. Of these, 20 analytes, including those involved in inflammation and barrier disruption like IFNγ, IL-31, and IL-13, were significantly increased in Veh-treated and OST-treated H1N1-infected dams compared with mock-infected controls; however, neither H1N1 infection nor OST treatment altered IL-22 concentrations (**Figure 7C-G**). These findings suggest that despite reducing corticosterone levels, antiviral treatment failed to resolve cytokine and chemokine responses, including those implicated in epithelial barrier disruption. Among colonic immune cells, OST also did not impact the effects of maternal H1N1 on frequencies of CD4+ or CD8+ T cell subsets (**Figure S5A-B**). OST treatment partially restored the percentages of total γδ T cells and IFNγ+ γδ T cells in H1N1-infected dams, resulting in an intermediate phenotype relative to mock-infected and Veh-treated dams (**Figure 7H-I**). In contrast, IL-17+ and CCR9+ γδ T remained reduced after OST treatment (**Figure 7J-K**). Percentages of total colonic macrophages and CX3CR1+ macrophages did not differ between mock- and H1N1-infected dams with and without OST treatment (**Figure S5C-D**). We also examined dendritic cells, which are essential for limiting reactivity to the gut microbiota and for mounting an optimal response to intestinal pathogens (49). The percentage of CD11c+CD11b- dendritic cells was increased by H1N1 infection and partially reduced by OST treatment (**Figure 7L**). Together, these findings indicate that OST mitigates some colonic cellular but not cytokine responses to infection, which might reflect the effects of OST on the gut microbiome and concentrations of corticosterone.

**Figure 7.**
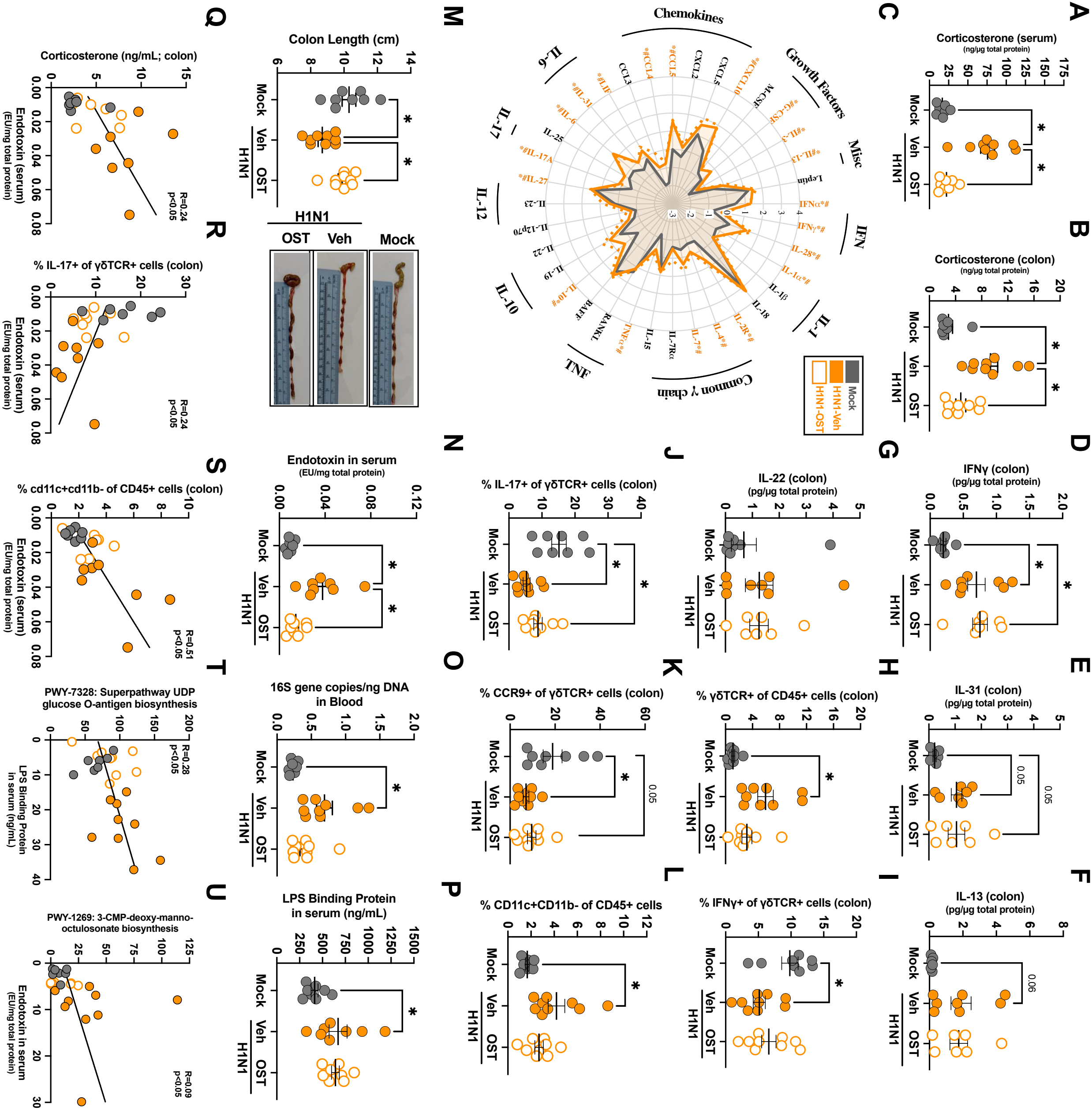
Oseltamivir treatment reduces maternal H1N1-induced gut barrier permeability but only partially resolves colonic γδ T cell dysfunction. Outbred CD1 dams at embryonic day (E) 10 were intranasally inoculated with media (mock; n= 8) or 10^3^ TCID50 of 2009 H1N1 (H1N1) and treated with the antiviral oseltamivir (OST; n=9) or vehicle (Veh; n=10). Corticosterone concentrations were measured in (A) serum and (B) colon homogenates by ELISA. Individual mice are indicated by symbols with the mean ± standard error from three independent replications. Significant differences (p < 0.05) were determined by a one-way ANOVA with multiple comparisons and are indicated by an asterisk (*). Cytokines were multiplexed and measured by Luminex in colon homogenates. (C) Analyte concentrations, normalized by total protein, were log10 transformed and shown in a radar plot. Welch’s t-test was applied for statistical test within each comparison; *mock vs Veh-H1N1, # Veh-H1N1 vs H1N1-OST, adjusted P <0.05. Individual cytokine concentrations for (**D**) IFNγ, (**E**) IL-31, (**F**) IL-13, and (**G**) IL-22 are shown. (**H-L**) A portion of the colon was used for immunophenotyping by flow cytometry. (**H**) Percentage of γδ T cells among CD45+ cells, and the percentage of (**I**) IFNγ+, (**J**) IL-17+, and (**K**) CCR9+ among γδ T cells. (**L**) Percentage of dendritic cells (CD11c+CD11b+) among CD45+ cells. (**M**) Colon length was measured, with representative images from mock- and H1N1-infected veh and OST dams shown. (**N**) Endotoxin was also analyzed in serum by Pierce Chromogenic Endotoxin Quantification. (**O**) 16S gene copies measured in DNA extracted from whole blood and normalized to the total amount of DNA per sample. (**P**) LPS-binding protein was measured by ELISA. Individual mice are indicated by symbols with the mean ± standard error from three independent replications. Significant differences (p < 0.05) were determined by a one-way ANOVA with multiple comparisons and are indicated by an asterisk (*). (**Q-T**) Correlations between markers of intestinal permeability and host or microbial measures in mock-infected (grey) and H1N1-infected (orange) mice at 6 dpi. (**Q**) Correlation between colonic corticosterone and endotoxin in the serum, (**R**) frequency of IL-17+ cells among colonic γδ T cells and serum endotoxin, (**S**) dendritic cells and serum endotoxin, (**T**) superpathway of UDP-glucose derived O-antigen building block biosynthesis and serum LPS-binding protein, and (**U**) superpathway of CMP-3-deoxy-D-manno-octulosonate biosynthesis andendotoxin. Each symbol represents an animal, and lines show simple linear regression. Individual mice are indicated by symbols, with the mean ± standard error from three independent replications (n = 13-20 mice/group). Significant differences (p < 0.05) were determined by a two-tailed unpaired t-test and are indicated by an asterisk (*).

We determined if the improved steroidal and cellular profiles in the colon following treatment of H1N1-infected dams with OST could restore colon length and epithelial barrier integrity. Treatment of H1N1-infected dams with OST increased colon length and reduced serum endotoxin, 16S gene copies, and serum LPS-binding protein to levels that were comparable with mock-infected dams (**Figure 7M-P**). Spearman correlation analysis of morbidity, lung, serum, and colon measures highlighted that pulmonary immune activation, colonic changes were significantly associated with markers of bacterial translocation (**Figure S6**). Among the colonic measures that OST partially restores, lower serum endotoxin correlated with higher percentages of IL-17+ γδ T cells and with lower corticosterone, dendritic cells, and microbial 3-CMP-deoxy-manno-octulosonate biosynthesis (PWY-1269) (**Figure 7Q-T**). The LPS biosynthesis pathway PWY-7328 (Superpathway UDP glucose O-antigen biosynthesis) also was significantly correlated with serum LPS-binding protein (**Figure 7U**). Collectively, these data show that H1N1-induced gut barrier disruption was partially reversed by antiviral treatment.

## Discussion

Pregnancy is a complex physiological state that changes the functioning of diverse tissues and cells to support the growth and development of an allogenic fetus(es). The hormonal, immunological, and microbiological changes that occur during pregnancy can put pregnant women at greater risk for severe outcomes from infectious diseases, including those caused by respiratory pathogens (12). While the hormonal and immunological implications of IAV during pregnancy have been explored (1), effects of IAV on the gut microbiota during pregnancy have not been considered as a mechanism of severe disease outcomes. The gut microbiota can influence pulmonary immunity through the gut-lung axis, allowing microbial metabolites, cytokines, hormones, and endotoxins to enter the bloodstream and link the gut and lungs (50). We show that H1N1 infection during pregnancy causes pulmonary inflammation and colonic changes, including epithelial barrier disruption, γδ T cell dysfunction, and systemic bacterial translocation, despite the absence of detectable infectious virus in the intestine. Consistent with increased barrier permeability, functional profiling of the gut microbiome revealed significant increases in genes associated with LPS biosynthesis and transport, aerobic respiration (including terminal oxidases induced during intestinal inflammation), and cardiolipin synthase, which mediates production of the proinflammatory bacterial lipid cardiolipin. Oseltamivir treatment, which reduced infectious H1N1 in the lungs, improved maternal disease and fetal outcomes despite only partially attenuating the pulmonary and colonic inflammation. Oseltamivir improved barrier function and completely reversed the modulation of microbiome function in dams, but inflammation and some barrier abnormalities persisted despite reduced infectious virus. While oseltamivir did not fully reverse the effects of H1N1 on pulmonary and gut inflammation, it did improve disease outcomes possibly through effects on the gut microbiome.

H1N1 infection of pregnant dams caused maternal morbidity and reduced fetal mass, accompanied by increased inflammatory cytokine production and immune cell infiltration in both the intestines and lungs. This was characterized by increased IFNγ+ (Th1) and IL-17+ (Th17) CD4+ T cells, and expansion of CX3CR1+ CD4+ T cells, a marker that identifies highly differentiated CD4+ effector cells (51), in the lungs. While CX3CR1+ is predominantly studied as a marker of terminally differentiated CD8+ T cells, a previous study reported minimal CX3CR1 expression on CD4+ T cells in IAV-infected non-pregnant mice (52), in contrast to what we observed with pregnant mice. A parallel shift was observed within CD8+ T cells, with increased frequencies of cytotoxic (GZB+), IFNγ+ (Tc1), IL-17+ (Tc17), and CX3CR1+ CD8+ T cells, despite no change in the total CD8+ T cell population, suggesting enhanced effector differentiation rather than expansion in response to H1N1 during pregnancy. Infected dams also had increased total pulmonary γδ T cells, with an increase in IFNγ+ and a decrease in IL17+ γδ T cells. This differs from previous reports in non-pregnant mice, where γδ T cells are a dominant source of IL17A during IAV infection and are required for efficient pulmonary virus clearance (53, 54). Differences between this study and previous reports may be explained by the timing of tissue collection (6 dpi versus 3 dpi) or pregnancy-associated hormonal and immune adaptations that favor an IFNγ response. In our model, this IFNγ response was evident across CD4+, CD8+, and γδ T cells, and was considerably more pronounced than the corresponding IL-17 response. Pulmonary immune cells have been shown to influence the intestinal immune environment during IAV infection, mediated in part through IFNγ production by lung-derived CCR9+ CD4+ T cells that are recruited into the small intestine (55).

Despite the absence of detectable infectious virus in the intestine, H1N1 infection during pregnancy caused changes in the large intestine, including reduced colon length, altered barrier integrity, and inflammation. Colon shortening is a well-established hallmark of intestinal inflammation and colitis (30). The colon shortening observed in H1N1-infected dams is consistent with reports in non-pregnant mice, in which colon shortening and intestinal injury peak at 7 days after H1N1 infection (30). This is also consistent in the context of pregnant C57BL/6NTac mice, where H3N2 infection results in a dose-dependent decrease in colon length at 2 and 7 dpi (31). In non-pregnant mice, H1N1 infection causes intestinal injury despite the absence of viral replication in the gut (24, 30), mediated in part by pulmonary type I IFN signaling that depletes anaerobic bacteria and promotes Proteobacteria expansion in the intestine (24). In the colon of H3N2-infected pregnant mice, RORγt+, IL17F+, IL17A+RORγt+, and IL17F+RORγt+ T cells are decreased, with no significant changes in IL17A+ or IFNγ+ CD4+ T cells (31). We did not observe changes in IFNγ+ or IL17A+ CD4+ T cells in the colon of H1N1-infected dams.

While the CD4+ and CD8+ T cell subsets were largely unchanged, we observed significant changes in the γδ T cell population. Intestinal γδ T cells help maintain intestinal barrier integrity, and mice lacking them show greater mucosal injury and delayed repair in dextran sulfate sodium-induced colitis (56). In H1N1-infected dams, the total γδ T cell population expanded in the colon, but the IFNγ+, IL17+, and CCR9+ subsets were reduced, indicating a population less able to produce effector cytokines and home to the gut during pregnancy. This occurred alongside a colonic cytokine profile skewed toward barrier disruption, with increased IL-13 and IL-31, which have been linked to epithelial barrier dysfunction (36, 57), and a trend toward increased IFNγ, which can promote epithelial barrier permeability (58). IL-27, a cytokine previously shown to increase colonic epithelial cell proliferation and associated with epithelial repair (39), was also increase; however, IL-22, central to epithelial regeneration and antimicrobial defense (59), was unchanged, suggesting that the barrier-disruptive signals were not met with an adequate repair response. When intestinal epithelial integrity was examined, H1N1-infected dams had increased serum endotoxin, LPS-binding protein, and blood 16S gene copies, suggesting an impaired intestinal barrier. The percentage of IL17+ γδ T cells was inversely correlated with serum endotoxin, suggesting a link between γδ T cell dysfunction and bacterial translocation; however, further studies are needed to understand this relationship. Elevated circulating and colonic corticosterone also may contribute to intestinal barrier leakage because corticosterone reduces colonic tight junction proteins such as claudin-1, occludin, and ZO-1 and has been previously reported to increase epithelial permeability in mice (60, 61). Together, impaired γδ T cell function, a cytokine profile associated with barrier disruption, and elevated corticosterone may each contribute to the loss of barrier integrity in H1N1-infected dams.

Host immune responses may not fully explain the increased translocation of bacterial products. Because gut bacteria are a major source of LPS, we examined the microbial changes in these dams that may also contribute to this translocation. H1N1 infection significantly modulated gut microbiome function in pregnant dams. While changes in microbiome composition have been characterized during IAV infection (21–24), few studies have done functional profiling, and none have done so in the context of H1N1 infection during pregnancy (25, 50). Consistent with decreased intestinal barrier integrity and increased serum endotoxin in our study and others (30), LPS biosynthesis was significantly enriched within the microbiomes of H1N1-infected dams. Thus, H1N1 infection may shift the microbiome toward increased LPS synthesis capacity, further contributing to intestinal and systemic inflammation. An increased capacity to synthesize LPS has been reported in H3N2 infection of nonpregnant mice (25). As a consequence of intestinal inflammation, H1N1 infection significantly enriched aerobic respiration in the microbiome. H1N1 infection also significantly depleted multiple amino acid biosynthesis pathways, including branched-chain amino acids, arginine, and tryptophan. The microbiome contributes to the host amino acid pool (62), and nonpregnant mice infected with H1N1 have significantly lower circulating amino acids, including arginine, tryptophan, and others (63). Tryptophan can be metabolized by gut microbes to produce indoles, which interact with Aryl hydrocarbon receptors on host cells, leading to enhanced intestinal barrier integrity and immune modulation. Further, the product indole-3-propionate decreased IAV infection severity when supplemented *in vivo* (25). Collectively, increased LPS synthesis capacity and reduced biosynthesis of amino acids that support barrier function suggest that microbial functional changes may also contribute to the loss of barrier integrity and bacterial translocation in H1N1-infected dams.

To determine whether the gut phenotype depends on viral replication, we treated infected dams with OST, which fully improved fetal growth despite only partially rescuing maternal morbidity. Treatment significantly reduced pulmonary viral titers and improved select cytokine and T cell responses in the lungs, including CX3CR1+CD4+ and γδ T cells; however, Th1, Th17, cytotoxic T cells, IFNγ+CD8+, CX3CR1+CD8+ T cells, and IFNγ+ and IL17+ γδ T cells were not impacted by treatment with OST. Previous studies reported that mice infected with PR8 H1N1 or H3N2 and treated with OST have fewer effector CD4+ and CD8+ T cells in the lung or bronchoalveolar lavage fluid; however, in those studies the antiviral was administered prophylactically, beginning 4 hours before infection and continuing daily after infection (64, 65). To improve clinical relevance, we began treatment 48 hours post-infection, which mirrors the recommended treatment window for people. Oseltamivir is the only approved antiviral for pregnant women with suspected or confirmed influenza infection; therefore, understanding the effects on the lung and distal mucosal sites is clinically important. In the colon, OST normalized corticosterone and colon length, highlighting that the systemic stress response and gross colonic pathology associated with H1N1 infection severity were largely reversed by antiviral treatment. However, immune and epithelial barrier changes were not fully recovered. Colonic IFNγ, IL-13, and IL-31 remained elevated, while OST modestly reduced the H1N1-induced increases in total γδ T cells, IFNγ+, IL17+, and CCR9+ γδ T cells, and dendritic cells. While OST treatment of infected dams returned serum endotoxin levels to baseline, neither blood 16S gene copies and LPS-binding protein were affected by treatment with OST, which may reflect differences in the routes of translocation, clearance kinetics of these markers, or ongoing systemic inflammation.

In contrast to the host immune phenotype, OST treatment mitigated alterations of the gut microbiome during H1N1 infection. Oseltamivir restored the functional profile of the gut microbiome and reversed the modulation of 228 Pfams, including nitrate respiration genes, a functional signature of intestinal inflammation, as well as polyamine biosynthesis pathways and genes involved in LPS biosynthesis. The normalization of microbial LPS biosynthesis with OST paralleled the normalization of serum endotoxin. Microbial LPS biosynthesis also remained correlated with serum endotoxin and LPS-binding protein when OST-treated dams were included, suggesting that microbial LPS production contributes to circulating endotoxin during IAV infection. The restoration of microbial function by OST treatment, in contrast to the incomplete recovery of the maternal immune responses, raises the possibility that the microbiome contributes to the improvement in fetal growth restriction with OST treatment. Future studies should explore how H1N1 and OST treatment impact transfer of the gut microbiome or its products from mother to offspring.

This study provides an integrated view of intestinal immunity, barrier integrity, and microbiome function in pregnant mice during H1N1 infection and established that OST protects both mother and offspring more so through modulation of the gut microbiome rather than through reduced inflammation at mucosal barriers, including the lungs and intestines. Several limitations should be considered when interpreting these findings. We performed our analyses at a single time point (6 dpi), chosen because our previous work showed peak maternal disease and placental inflammation at this time point during maternal H1N1 infection (1). Future studies should consider the kinetics of virus replication, inflammation, and intestinal changes, including whether infection-induced changes resolve after delivery. While we observed impaired barrier integrity based on markers of bacterial translocation, we did not directly measure intestinal permeability (FITC-dextran), tight junction proteins, or intestinal morphology, which should be measured in future studies. Longitudinal sampling before and after pregnancy, together with assessment of offspring after birth in the context of antiviral treatment, would also clarify the effects of H1N1-induced intestinal changes on maternal and fetal health. In conclusion, H1N1 infection during pregnancy induces colonic inflammation, γδ T cell dysfunction, bacterial translocation, and a shift in the gut microbiome toward increased LPS biosynthesis, all in the absence of detectable local viral replication. Therapeutic OST treatment restored corticosterone, colon length, microbial function, and prevented fetal growth restriction, while only partially resolving maternal immune responses, highlighting that the maternal microbiome might be a critical predictor of fetal health during maternal influenza infection.

## Materials and Methods

### Mice

Timed pregnant 8–12-week-old CD-1 IGS mice were received from Charles River Laboratories at embryonic day 8 (E8) and acclimated to housing prior to virus infection at E10 (1). Mice were singly housed under standard animal biosafety level 2 (ABSL2) conditions with *ad libitum* access to standard rodent chow and water in the Johns Hopkins Bloomberg School of Public Health facility. All animal experiments were conducted in accordance with the guidelines set forth by the National Institutes of Health Guide for the Care and Use of Laboratory Animals and were approved by the Institutional Animal Care and Use Committee (Protocol MO24H150). Efforts were made to minimize animal suffering, and all studies were designed to use the minimum number of animals necessary to achieve statistical significance.

### H1N1 Virus Growth and Infection

A/California/04/09 H1N1 (2009 H1N1) with a PB2 E158G mutation was generously provided by Dr. Daniel Perez (University of Georgia) with viral stocks generated by Dr. Andrew Pekosz (Johns Hopkins University). Working stocks were prepared using Madin-Darby canine kidney (MDCK) cells. For infections, mice were anesthetized via intraperitoneal injection of a ketamine/xylazine cocktail (80mg/kg ketamine, 5 mg/kg xylazine) prior to inoculation. Mice were intranasally inoculated with 10^3^ TCID_50_ of 2009 H1N1 in 30μL of DMEM or 30μL of DMEM (mock). Mice were monitored daily for rectal temperature, body weight and appearance of clinical signs at consistent times each day until tissue collection at 3- or 6-days post infection (dpi).

### Oseltamivir Treatment

Oseltamivir was administered at 10 mg/kg in 100 uL of water twice per day by oral gavage (66). Treatment with oseltamivir started at 2 dpi to reflect the antiviral treatment timeline recommended for severe influenza virus infection in humans. Treatment continued until tissue collection at 6 dpi. A subset of dams received vehicle only as a control group.

### Tissue Collection and Homogenization

At 6 dpi, pregnant mice were euthanized via ketamine/xylazine overdose (160 mg/kg ketamine and 10 mg/kg xylazine) followed by cardiac exsanguination. Tissues were immediately collected and either flash frozen for further processing or placed in cold phosphate buffered saline (PBS) for flow cytometry analysis. The right cranial lung lobe and around one third of the large intestine were frozen for virus quantification, cytokine/chemokine analysis, and downstream ELISAs. The left lung lobe and remaining portion of the colon were placed in phosphate buffered saline (PBS) for flow cytometry analysis. For tissue homogenization, frozen tissues were thawed, weighed, and placed into Lysing Matrix D tubes (MP Biomedicals, Santa Ana, CA, USA) with a minimum volume of 400 uL and a maximum volume of 1,200 uL of PBS (accounting for 10% weight/volume). Tissues were homogenized at 4.0 m/s for 45 seconds in an MP Fast-prep 2 5G instrument (MP Biomedicals, Santa Ana, CA, USA) and then centrifuged at 500 g for 5 minutes. Supernatants were collected, aliquoted, and stored at –80C for downstream analysis.

### Virus Quantification

Virus was quantified in lung or colon homogenates by tissue culture infectious dose 50 (TCID_50_) as previously described. Briefly, supernatants from tissue homogenates were serially diluted and plated onto MDCK cells and incubated for 7 days at 32°C and 5% CO_2_. Cells were then fixed for 1 hour with 4% formaldehyde and then stained for 4 hours with naphthol blue black. Plates were then evaluated for cytopathic effects, and the calculation of the TCID_50_ titer was performed using the Reed-Muench method.

### Enzyme-Linked Immunosorbent Assays (ELISAs)

Serum and colon corticosterone was measured by ELISA according to the manufacturer’s instructions (Arbor Assays K014-H). Lipocalin-2 (Abcam #ab199083) and LPS-binding protein (Abcam # ab269542) were measured by ELISA according to the respective manufacturer’s instructions. Endotoxin was measured using the Thermo Scientific Pierce Chromogenic Endotoxin Quantification kit following the manufacturer’s instructions.

### 16S Gene Copy Quantification

Total 16S gene copies were quantified by quantitative polymerase chain reaction (qPCR) of the V6 region of the bacterial 16S rRNA gene using the universal primer set, consisting of four forward primers (967F-PP, 967F-UC3, 967F-AQ, 967F-S) and one reverse primer (1046R-S) as previously described (67). DNA was extracted from whole blood (Qiagen # 69504) following the manufacturer’s instructions. Each 20µL reaction contained 10µL PowerTrack SYBR Green Master Mix (ThermoFisher #A46109), 0.25µL of each forward primer, 1µL of reverse primer, 6µL of nuclease-free water, and 2µL of diluted template DNA. Amplification was performed on an Applied Biosystems instrument. All samples were run in duplicate and no-template controls were included on each plate. A quantitative standard was prepared from genomic DNA extracted from Escherichia coli K-12 culture. Culture density at harvest was OD600=2.0, corresponding to approximately 1.6 × 10^9^ cells/mL), and given the seven 16S rRNA gene copies present in the K-12 genome, a theoretical yield of 1.12 × 10^10^ 16S rRNA gene copies. Genome copy number was calculated from the mass of a single E. coli K-12 genome (4.6 Mb double-stranded DNA; 2.87 × 10^9^ DA), giving approximately 3.2 × 10^6^ genome equivalents/µL. Multiplying by seven 16S rRNA gene copies per genome resulted in approximately 2.2 × 10^7^ 16S rRNA gene copies/µL of undiluted standard, equivalent to 4.4 × 10^7^ 16S rRNA gene copies per 2µL reaction. Tenfold serial dilutions of stock were prepared in nuclease-free water and run in duplicate on each plate. Sample copy numbers were interpolated from the linear regression of Cq against log_10_ copy number and then corrected for the concentration of DNA per sample.

### Cytokine Multiplex Assays

Cytokines and chemokines in the lung and colon homogenates were multiplexed using the Immune Monitoring 48-Plex Mouse Procartaplex Panel (Thermo Fisher Scientific EPX480-20834-901) miniaturized with the Curiox DA-Bead DropArray platform as described (1).

### Flow Cytometry

Lungs were harvested, and the left lobe was placed immediately into cold RPMI-1640 containing 10% FBS and kept on ice until further processing. Tissue was transferred into 1 mL of pre-warmed digestion media (lung primary media [RPMI-1640 (ThermoFisher #11875119) supplemented with 2.5% FBS, 10 mM HEPES (ThermoFisher #15630080), and 1 mM EDTA (Corning Cat# 46-034-Cl)] containing collagenase II (ThermoFisher # 17101015) and DNase I (Millipore Sigma # 4536282001) and finely minced with dissection scissors on ice. Tissues were then gently mashed with a plunger and incubated at 37°C for 30 min with intermittent vortexing every 5 min. Digests were then passed through a 70 µm cell strainer into a fresh conical tube and washed with FACS buffer (PBS containing 1% FBS, 25 mM HEPES, and 1 mM EDTA). Cells were pelleted at 1000 rpm for 5 min at 4°C, resuspended in Ammonium-Chloride-Potassium (ACK) lysis buffer (Quality Biological #118-156-101) and incubated for 5 min at room temperature to lyse erythrocytes. After sufficient red blood cell lysis, cells were centrifuged and resuspended in Iscove’s Modified Dulbecco’s Medium (IMDM) containing 1% FBS and 1% penicillin-streptomycin. Viable cell counts were determined on a Nexcelom Cellometer using Viastain AOPI Staining Solution (Revvity #CS2-0106) at a 1:1 dilution.

Intestinal tissues were processed following a previously published protocol with small changes (68). Briefly, tissues were collected into cold RPMI-1640 containing 10% FBS and kept on ice until further processing. Tissues were cleaned on ice-cold HBSS-soaked paper towels: mesenteric fat was removed with curved forceps, Peyer’s patches were excised from the small intestine with fine scissors, and luminal contents were expressed by applying gentle pressure with blunt forceps. Intestines were opened longitudinally, washed in ice-cold HBSS, and gently scrubbed to remove mucus. To remove the epithelial layer, tissues were transferred to 15 mL of pre-warmed HBSS containing 10 mM EDTA, 10 mM DTT (MilliporeSigma # 10708984001), and 2% FBS, incubated at 37°C for 15 minutes with light vortexing every 5 min, and then followed by vigorous vortexing at maximum speed for 10 seconds. Tissue was separated from the epithelial cell–containing supernatant using a fine mesh strainer, scrubbed briefly on a clean paper towel, and returned to ice-cold RPMI-1640. Cleaned tissue was then cut into small pieces and transferred into 5 mL of digestion media consisting of RPMI-1640 with 2% FBS, 100 U/mL DNase I, and Liberase TL (Millipore Sigma # 05401020001) at 31.25 µg/mL for small intestine or 62.5 µg/mL for large intestine. Samples were vortexed, vented, and incubated at 37°C with intermittent agitation every 5 min for 35 min (small intestine), 50 min (large intestine), or 20 minutes (cecum). Following digestion, samples were vortexed vigorously for 10 s and passed through a 100 µm cell strainer pre-wet with HBSS, with residual tissue crushed using the back of a 3 mL syringe plunger and washed through with HBSS. Cells were pelleted at 500 × g for 10 min at 4 °C and resuspended in 1 mL IMDM + Glutamax containing 10% FBS. Viable cell counts were determined on a Nexcelom Cellometer using AOPI ViaStain at a 1:1 dilution.

Viable cell counts were determined on a Nexcelom Cellometer using AOPI ViaStain at a 1:1 dilution. Cell concentrations were then adjusted to 1 × 10^6^ cells/mL for stimulation with a cytokine stimulation cocktail (ThermoFisher #00-4970-03; 1:500 dilution). One hour into stimulation, Golgi stop (BD Biosciences #554724; 1:10,000) was added to cells. Cells were incubated for an additional 4 hours. Cells were washed and added to a round bottom plate for staining. Zombie NIR Fixable Viability dye (BioLegend #423105) was reconstituted in PBS and diluted 1:100. Cells were resuspended in viability dye and incubated in the dark for 20 min at room temperature. Cells were then washed with PBS, resuspended in Fc block (BD Biosciences #554142), and incubated for 15 minutes at 4°C. Extracellular staining antibody cocktails (**Table S3**) were prepared in 1X BD Horizon Brilliant Stain Buffer (BD Biosciences #566349). Cells were washed in FACS buffer, resuspended in 100 µL of antibody cocktail, and incubated in the dark for 30 minutes at room temperature. Following this, cells were washed in FACS buffer, and permeabilized with 100 µL of 1X Foxp3 Fix/Perm (ThermoFisher #00-5523-00) and incubated for 45 minutes at 4°C. Cells were washed twice with 1X BD Perm/Wash buffer (ThermoFisher #00-5523-00) and then with FACS buffer. Cells were resuspended in 100uL of intracellular antibody cocktail (**Table S4**) prepared in 1X BD Perm/Wash buffer (ThermoFisher 00-5523-00) and incubated for 45 minutes at 4°C. Cells were washed with FACS buffer, transferred to FACS tubes, and run on a BD Symphony A3 flow cytometer courtesy of the Bloomberg Flow Cytometry and Immunology Core. Flow cytometry data were analyzed using FlowJo software (v10.10.2; BD Biosciences). Gating strategies for T cell and macrophage populations for lungs and colon are shown in **Supplemental Figures 7-10**, respectively.

### DNA extraction and shotgun metagenomic sequencing library preparation

Free-drop fecal samples were collected at 3 and 6 dpi and immediately flash-frozen for processing. DNA was extracted from one fecal pellet using the Qiagen DNeasy PowerSoil kit (Qiagen, Gaithersburg, MD, USA). Following extraction, 1 ng of DNA was processed following the Nextera XT Library preparation workflow. Briefly, genomic DNA was initially tagmented, after which dual indexes and terminal complementary flow cell oligos were added. Libraries were cleaned using AMPure XP beads (Beckman Colter, Indianapolis, IN, USA) in a 3:2 ratio. Library quality was checked using the Agilent High Sensitivity D5000 ScreenTape (Santa Clara, CA, USA). Normalized libraries were pooled, diluted, and sequenced using the Illumina NovaSeq X Plus 10B (PE150) platform (Novogene, China) to an average depth of 69,014,912 ± 2,137,224 reads . We included controls, including a negative extraction and negative PCR.

### Metagenomic Analyses

Raw reads were trimmed of low-quality bases, and low-quality reads were removed using BBduk (v37.62). Trimmed, high-quality reads were then mapped against the *Mus musculus* genome (GRCm39) using Bowtie2 (v2.2.5;(69)), and matching reads were removed.

#### Bacterial composition and function

To determine bacterial abundance, samples were profiled with Sylph (v0.9.0; (70)) using the mouse gastrointestinal bacterial catalog ((71)). Final feature tables were generated with Sylph-tax (v1.1.0;(70)) using the –c sequence_abundance flag. Functional profiling was performed with Humman (v3.8;(72)) using the Chocophlan database (v201901_v31). Gene family counts were regrouped into Pfam and KO, and all feature tables were unstratified and renormalized to express copies per million (cpm) using Humann-provided utility scripts. Any feature present in only one sample was removed before analyses. Canberra distance of bacterial composition and functional features (gene family, Pfam, KO) were calculated using Phyloseq (v1.48.0; (73)), while alpha diversity was calculated using Microviz (v0.12.7(74)). Differential species and functional features were calculated using ANCOM-BC (v2.6.0; (75). Features were considered significant at q<0.05. Panels were generated using ggplot2 (v4.0.2) and Graphpad Prism software (v11.0.2). Spearman correlations were calculated using *corr* from the psych package (V2.6.5; (76)).

#### Viral genome annotation and characterization

To predict viral genomes from our data, cleaned reads were assembled using Megahit (v 1.2.9; (77)) using the –meta-large flag. Contigs >2500bp were then passed to GeNomad (v1.11.0; (78)) for viral genome prediction. Predicted viral genomes were assessed for quality using CheckV (v0.9.0; (79)) with the v1.2 CheckV database. Genomes at medium quality or higher (high quality and complete) were retained. Genomes were then clustered at 95% average nucleotide identity using an all-vs-all BLAST strategy. The longest contig was used as a cluster representative. Viral taxonomy was assigned using GeNomad, and bacterial host taxonomy was assigned using Iphop (v1.3.3; (80)) using the Aug2023_rw database. Viral lifestyle was determined using BACPHLIP (v0.9.6; (81)) and retained annotations with a confidence score of |0.7| To calculate the abundance of each genome, samples were profiled with Sylph (v0.9.0; (70)) with a custom database of representative viral genomes using the -c 100 flag. Final feature tables were generated with Sylph-tax (v1.1.0; (70)) using the –c sequence_abundance flag.

### Statistical Analyses

All statistical analyses were performed using GraphPad Prism v10.1 (GraphPad Software, Boston, MA). Data are presented as mean ± SEM unless otherwise stated. The statistical test applied to each dataset, the number of animals per group, and the number of independent experiments are indicated in the corresponding figure legend. Differences were considered statistically significant at p<0.05.

## Acknowledgements

We thank the expert animal care staff at the Bloomberg School of Public Health and the Johns Hopkins BD Immunology and Flow Cytometry Core for use of equipment. We thank the Davis and Thompson laboratories for detailed discussions about these data.

## Data Availability

All sequence files and sample information have been deposited at NCBI Sequence Read Archive, NCBI BioProject: PRJNA1522434. Any additional data that support the findings of this study can be made available upon request from the corresponding author.

## Author Contributions

Conceptualization: BS, JS, SLK

Methodology: BS, HAH, MAP, PC, HSP, JPH, JS, SLK

Investigation: BS, HAH, MAP, JAL, SC, OH, PC, HSP, KC

Visualization: BS, HAH

Funding acquisition: SLK

Project administration: JS, SLK

Supervision: JS, SLK

Writing – original draft: BS, HAH, JS, SLK

Writing – review & editing: all authors

